# Role of Kdm6a in the regulation of adult cardiomyocyte function and transcriptional landscape

**DOI:** 10.64898/2026.12.04.771360

**Authors:** L. Eichenlaub, E. Ratkai, N. Gladow, M. Kohlhaas, A. Nickel, F Imdahl, C. Maack, J.P. Junker, U. Hofmann, M. Becker

## Abstract

The histone demethylase KDM6A regulates diverse biological processes, including DNA damage responses, cellular differentiation, and cardiac development. To investigate its function in the adult heart, we generated a tamoxifen-inducible, cardiomyocyte-specific Kdm6a knockout mouse model. Six months after Kdm6a inactivation, female mice displayed enhanced systolic performance compared with control animals. Consistent with this finding, isolated Kdm6a-deficient cardiomyocytes exhibited accelerated contraction-relaxation kinetics. In addition, altered Ca²⁺ handling and impaired reactive oxygen species (ROS) clearance were observed under stress conditions. To define the transcriptional consequences of Kdm6a inactivation in the adult heart under steady-state conditions, we performed single-nucleus multiome analyses of left ventricular tissue. These analyses revealed differential regulation of gene programs associated primarily with oxidative metabolism and myocardial contraction. Integration of transcriptomic and chromatin accessibility data pointed to a possible increase in MEF2-associated transcriptional activity, with a reduction in *Hdac4* transcript levels. Together, our findings suggest that KDM6A contributes to controlling cardiomyocyte contractile and metabolic function and suggest that loss of KDM6A promotes a transcriptional state associated with enhanced cardiac performance.

## Introduction

Chromatin remodelling is a fundamental regulatory mechanism that dynamically modulates chromatin architecture to control DNA accessibility and gene expression. A central component of chromatin remodelling is the reversible post-translational modification of histones, which plays essential roles in cardiac development and homeostasis. Conversely, dysregulation of histone modifications contributes to the pathogenesis of diseases including cardiac disease (Bauer & Martin, 2017; Shi *et al*, 2022). More than 150 post-translational histone modifications have been identified, among them histone methylation, acetylation, sumoylation, ubiquitination, ADP-ribosylation, proline isomerization and phosphorylation.

The importance of chromatin regulation in cardiac biology is underscored by the observation that mutations in genes encoding chromatin-modifying factors are associated with congenital heart disease (Bauer & Martin, 2017). Many of these factors function as writers, erasers, or readers of activating histone H3 lysine 4 methylation (H3K4me) or repressive histone H3 lysine 27 methylation (H3K27me) marks. During cardiac development, promoters and enhancers of key cardiac developmental genes, including *Gata5, Irx4, Myocd, Zfpm2, Wnt2* or *Smarcd3*, are characterized by bivalent chromatin domains containing H3K4me and H3K27me marks, which permit precise temporal control of gene expression programs required for lineage specification and differentiation (Wamstad *et al*, 2012).

Among the key regulators of these chromatin states are the histone methyltransferase complexes containing Enhancer of zeste homolog 2 (EZH2) and Pax transactivation domain-interacting protein (PTIP). EZH2 serves as the catalytic component of the Polycomb repressive complex 2 (PRC2) and mediates di- and tri-methylation of H3K27, thereby promoting transcriptional repression. PTIP, in contrast, is a component of COMPASS-like H3K4-methyltransferase complexes (MLL3/4) which are associated with transcriptional activation. Cardiac-specific deletion of *Ezh2* or *Ptip* in mice results in alterations in local and global histone methylation patterns leading to dysregulated gene expression of cardiac genes such as *Kcnip2* and *Six1* resulting in impairment of cardiac homeostasis (Delgado-Olguin *et al*, 2012; Stein *et al*, 2011).

In addition to PTIP, the X-linked H3K27me2/3-specific histone demethylase KDM6A (UTX) is a component of MLL3/4-containing COMPASS-like complexes that regulate H3K4 methylation-dependent transcriptional programs (Agger *et al*, 2007; Cho *et al*, 2007; Issaeva *et al*, 2007; van Nuland *et al*, 2013). KDM6A specifically removes the repressive H3K27me2 and H3K27me3 marks and thereby counteracts Polycomb-mediated gene silencing. KDM6A belongs to a family of H3K27 demethylases that also includes the autosomally encoded KDM6B (JMJD3) and the Y-chromosome-linked KDM6C (UTY). Notably, despite its structural similarity to KDM6A, KDM6C exhibits little or no detectable H3K27 demethylase activity due to a point mutation within its catalytic domain (Shpargel *et al*, 2012).

Accumulating evidence highlights an essential role for KDM6A during cardiac development. Global deletion of *Kdm6a* in mice causes severe developmental abnormalities, including profound defects in cardiac morphogenesis (Lee *et al*, 2012). Consistent with these findings, loss-of-function mutations in KDM6A are responsible for a subset of cases of Kabuki syndrome, a congenital disorder frequently associated with structural heart defects (Lederer *et al*, 2012). Together, these observations establish KDM6A as a key epigenetic regulator of gene expression programs governing cardiac development.

In contrast to its well-established developmental functions, the role of KDM6A in the adult heart remains poorly understood. Given its reported function in the maintenance and homeostasis of various adult tissues such as the gastrointestinal and renal epithelium as well as blood-forming tissue (Han *et al*, 2024; Huppertz *et al*, 2021; Kolev *et al*, 2023) KDM6A may also contribute to the maintenance of cardiomyocyte identity and cardiac homeostasis beyond development. To address this knowledge gap, we generated a novel mouse model enabling conditional inactivation of Kdm6a specifically in adult cardiomyocytes and used this model to investigate the contribution of KDM6A to regulation of chromatin accessibility and gene expression as well as cardiac function in the mature heart.

## Results

### Enhanced systolic function following cardiomyocyte-specific Kdm6a inactivation

We have established a novel mouse model based on the inducible cardiomyocyte-specific inactivation of the *Kdm6a* gene. Inactivation is achieved using tamoxifen-inducible Cre recombinase under the control of the α-MHC promoter (α-MHC MER-Cre-MER) (Fig.1A). RNA and protein expression analyses (Fig.1B,C) revealed an approximately 50% reduction in Kdm6a expression in Kdm6a deficient (-/-) total heart tissue compared with fl/fl control hearts 2 weeks and 6 months after tamoxifen treatment (treatment start at the age of 6-10 weeks). Interestingly, *Kdm6a* inactivation does not affect global H3K27me3 levels despite the reduction in KDM6A expression (Fig.1C). The autosomally encoded *Kdm6b* is also expressed in the heart, in addition to *Kdm6a*, and its expression remains unaffected upon *Kdm6a* inactivation (Fig.S1). Thus, KDM6B may compensate for the loss of KDM6A with regard to global H3K27 methylation levels.

**Fig.1:**
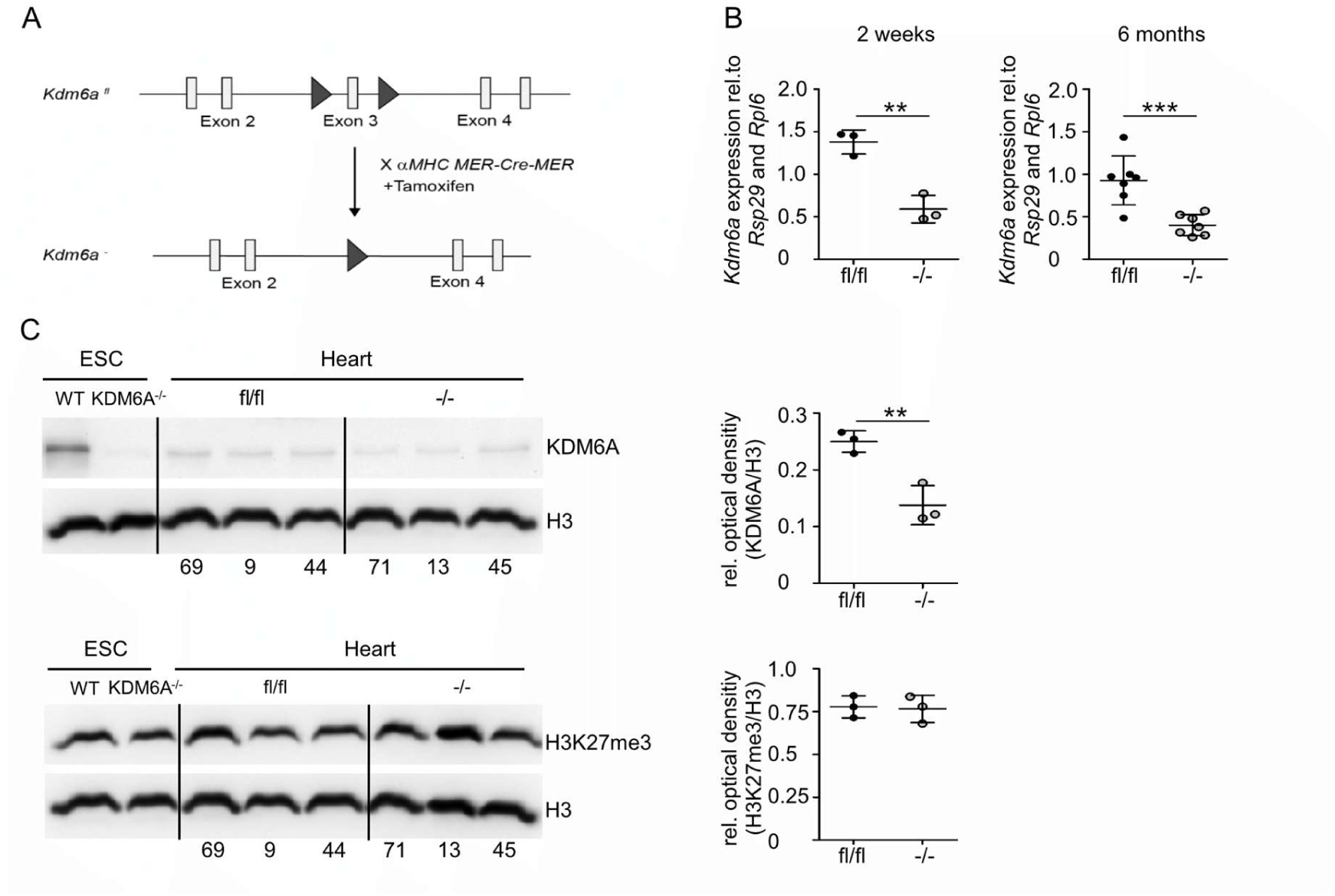
Inducible cardiomyocyte-specific *Kdm6a* deletion. **A)** Schematic representation of the intron-exon structure of the *Kdm6a* gene before and after Cre-mediated deletion. **B)** *Kdm6a* RNA expression in fl/fl and -/- hearts 2 weeks and 6 months after tamoxifen-induced *Kdm6a* deletion in cardiomyocytes. 2 weeks n=3 per genotype; 6 months n=7 per genotype. **C)** (left) Representative Western blot analyses of protein extracts from fl/fl and -/- hearts 2 weeks after *Kdm6a* deletion with KDM6A-, H3K27me3- and H3-specific antibodies. WT and Kdm6a-/- ES cell (ESC) protein extracts were loaded as a specificity control for the KDM6A antibody. Numbers indicate mouse IDs. (right) Quantification of band intensity relative to H3 band intensity. n=3 animals per genotype. **B)** and **C)** Data shown as mean with standard deviation, **=p<0.01, ***=p<0.001, two-tailed unpaired t-test.

To examine the consequences of conditional *Kdm6a* inactivation on the cardiac function of adult hearts, *Kdm6a* was inactivated in the cardiomyocytes of 6–10-weeks-old female mice by tamoxifen injection for three consecutive days, as outlined in Fig. 2A. Cardiac function was monitored by echocardiography at the basal state (prior to tamoxifen treatment), and at 2 months and 6 months after Kdm6a inactivation. As shown in the exemplary left ventricular echocardiograms (M-mode) of eight-month-old mice the end-systolic and end-diastolic diameters of the left ventricle were larger in fl/fl control hearts compared to -/- hearts (Fig.2B). Accordingly, *Kdm6a* inactivation led to significantly decreased end-systolic and end-diastolic left-ventricular volumes and increased systolic function reflected by significantly higher fractional shortening and ejection fraction after six months compared to fl/fl control animals (Fig.2C). We found no significant differences between tamoxifen-treated Mer-Cre-Mer transgenic mice and fl/fl mice, indicating that tamoxifen treatment and subsequent Cre induction do not account for the observed effects (Fig.S2). The functional differences between fl/fl control and -/- hearts at the 6 months time point were not associated with differences in heart weight (Fig.S3A). Hematoxylin and eosin (H&E) staining of myocardial sections revealed no apparent differences between fl/fl and -/- heart tissues (Fig.S3B). Furthermore, quantitative analyses of interstitial collagen and cardiomyocyte size, based on picrosirius red (PSR) and wheat germ agglutinin (WGA) stainings, revealed no differences in interstitial collagen content or cardiomyocyte size, respectively (Fig.S3C and D).

**Fig.2:**
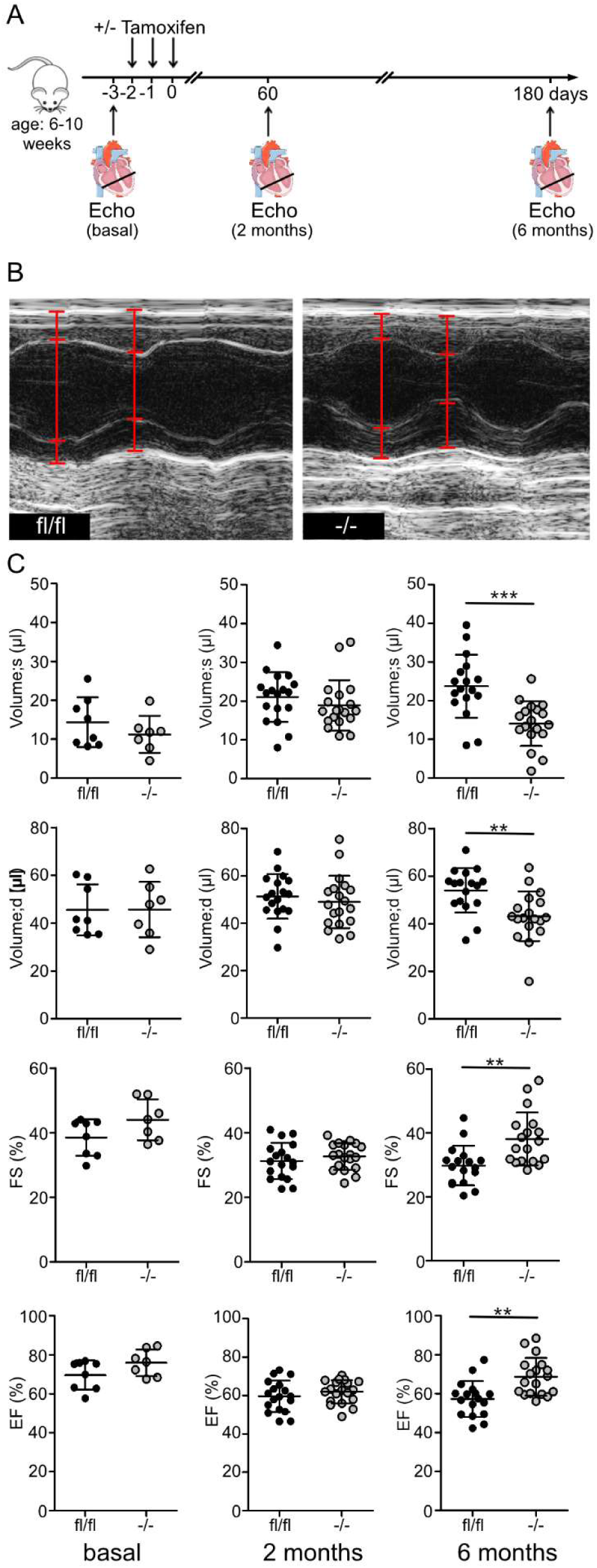
Improved systolic heart function after Kdm6a deletion. **A)** Schematic representation of the treatment regimen. αMHC-MerCreMer; Kdm6afl/fl female mice received tamoxifen (or vehicle) on three consecutive days at 6-10 weeks of age to induce cardiomyocyte-specific deletion of Kdm6a exon 3. One day prior to the start of tamoxifen (+) or control treatment (-) echocardiography (Echo) was performed (basal). Echocardiography was repeated at the 2 months (60 days) and 6 months (180 days) time points **B)** Exemplary echocardiogram (M-mode) of the left ventricle (LV) of control (fl/fl) and mutant (-/-) mice at the 6 months (180 days) timepoint. The red line shows the diameter of the LV at end-systole and end-diastole **C)** Echocardiographic analysis of cardiac function basal (d0), 2 and 6 months after *Kdm6a* deletion, basal fl/fl n=8, -/- n=7, 2 months fl/fl n=18, -/- n=19, 6 months fl/fl n=17, -/- n=18. Volume;s: systolic LV volume; Volume;d: diastolic LV volume; FS: fractional shortening; EF: ejection fraction. Data shown as mean with standard deviation, **=p<0.01, ***=p<0.001; two-tailed unpaired t-test.

Together, these data demonstrate that *Kdm6a* inactivation in adult cardiomyocytes results in a distinct functional phenotype characterized by enhanced systolic performance in the absence of structural remodeling.

### *Kdm6a* inactivation leads to moderate changes in mitochondrial membrane potential

Because altered contractile performance can be affected by myocardial ATP supply and mitochondrial energetic efficiency, we assessed mitochondrial respiration and membrane potential following the experimental setup shown in Fig. 3A. To analyse whether *Kdm6a* inactivation affects mitochondrial energy conversion efficiency, we measured oxygen consumption and membrane potential of isolated cardiac mitochondria during sequential transitions between substrate-supported respiration (state 2), ADP-stimulated oxidative phosphorylation (state 3), and oligomycin-induced ATP synthase inhibition (state 4).

**Fig.3:**
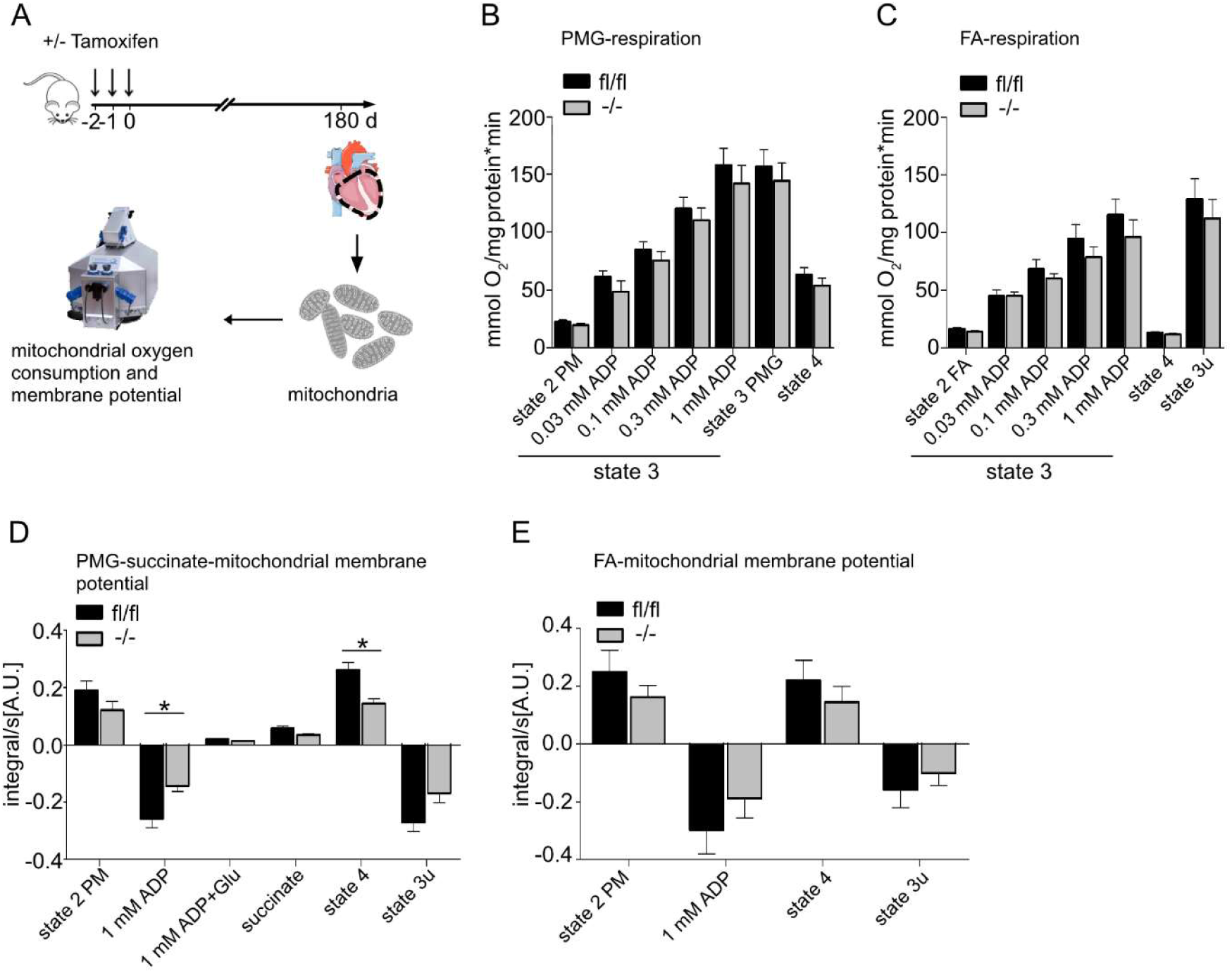
Respiration and membrane potential of mitochondria isolated from Kdm6afl/fl and Kdm6a-/- hearts. **A)** Experimental design. Mitochondira prepared from fl/fl and -/- hearts 6 months (180 d) time point were analyzed for oxygen consumption and membrane potential. **B)** and **C)** Respiration of isolated mitochondria supplied with pyruvate and malate (state 2 PM) and additional glutamate (state 3 PMG) **(B)** or fatty acids **(C)** as substrates in the absence and in the presence of ADP. **D)** and **E)** Changes in mitochondrial membrane potential in isolated mitochondria in the absence and in the presence of ADP with substrates pyruvate, malate and glutamate **(D)** or fatty acids **(E).** n=6 animals per group. Data is shown as mean with standard error of the mean, *=p<0.05, two-tailed unpaired t-test.

Analyses of mitochondrial respiration in the presence of different substrates, either pyruvate/malate and glutamate (PMG) or fatty acids (FA) (Fig.3B,C) showed no difference when only substrates (state 2) or increasing concentrations of ADP for monitoring of oxidative phosphorylation (state 3) were provided. Also, no difference was observed upon complex V inhibition by oligomycin (state 4). Furthermore, no difference in membrane potential was observed when the mitochondrial respiratory chain was uncoupled by 2,4-dinitrophenol (DNP) in the presence of FA (state 3u). Analysis of membrane potential changes over time showed that, in *Kdm6a*-/- derived mitochondria, the decrease in membrane potential in the presence of 1 mM ADP and pyruvate/malate was less pronounced than the change observed in Kdm6afl/fl derived mitochondria. We also observed that, in the presence of oligomycin (state 4), the membrane potential increase was smaller. These differences were only observed when pyruvate/malate was used as substrate, and not in the presence of FA (Fig.3D,E). Taken together, these data indicate that mitochondrial respiratory capacity remains largely preserved following *Kdm6a* inactivation. However, subtle alterations in mitochondrial membrane potential dynamics were observed under pyruvate/malate-supported respiration, suggesting a modest effect on mitochondrial bioenergetic regulation rather than a major respiratory effect.

### Altered calcium handling, accelerated contraction-relaxation kinetics, and increased ROS production in Kdm6a-/- cardiomyocytes

Besides ATP availability, reactive-oxygen species and calcium handling modulate cardiomyocyte contraction. Hence, we examined contractility, cytosolic calcium concentration (Indole-1 Acetoxymethyl ester (Indo1-AM)), mitochondrial redox status (autofluorescence NAD(P)H and FAD), and mitochondrial ROS production (2’,7’-dichlorofluorescein (DCF)) in cardiomyocytes under an experimental stress protocol that includes β-adrenergic stimulation (-/+ isoprenaline) and an increase in pacing rate (from 0.5 Hz to 5 Hz) (Fig.4A). These analyses revealed that cardiomyocytes showed no significant differences in diastolic and systolic sarcomere length in the unstressed and stressed condition (Fig.4B). In contrast the diastolic and systolic Ca^2+^ concentration (Fig.4C) was significantly reduced in Kdm6a-/- cardiomyocytes under β-adrenergic stress conditions. However, the relationship between diastolic and systolic Ca^2+^ concentration and sarcomere length did not indicate an altered Ca^2+^ affinity of the myofilaments (Fig.S4A). Despite the absence of evidence for altered myofilament Ca²⁺ sensitivity, the contraction and relaxation kinetics in the -/- cardiomyocytes (Fig.4D,E) exhibited significant acceleration. The mitochondrial redox status, measured by autofluorescence of NAD(P)H and FAD (Fig.4F) and the stability of the mitochondrial membrane potential (Fig.S4B), showed no differences, but the intensity of the mitochondrial membrane potential (Fig.4G) was significantly reduced and ROS production was increased under stress conditions, and following exogenous H₂O₂ challenge, as indicated by elevated DCF fluorescence (Fig.4H,I). In summary, *Kdm6a* inactivation alters cardiomyocyte calcium handling while increasing susceptibility to ROS accumulation under stress conditions and accelerates contraction-relaxation kinetics. These cellular changes may contribute to the enhanced systolic function observed in vivo.

**Fig.4:**
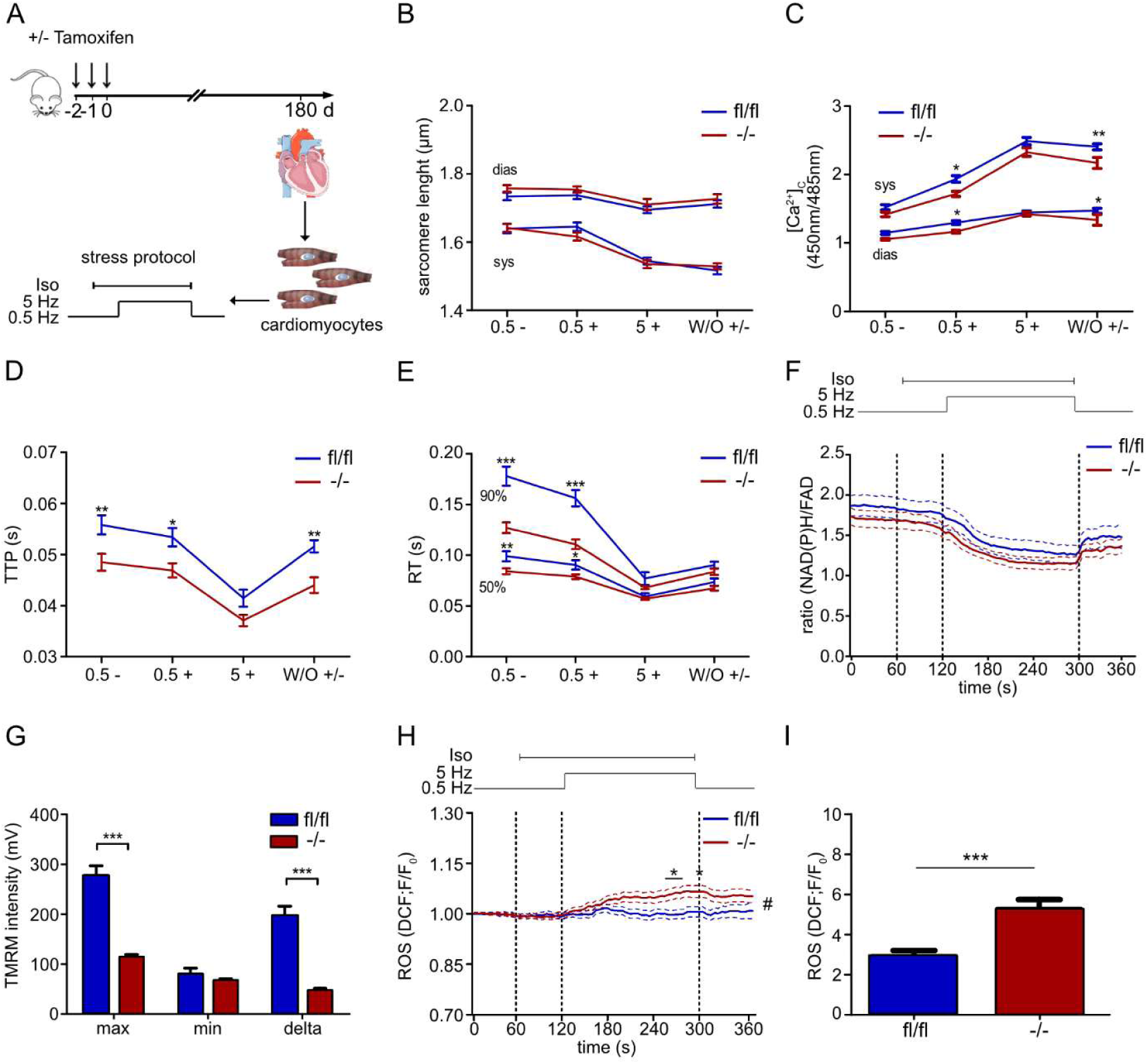
Ca^2+^ handling contractile properties and ROS handling of Kdm6a-/- cardiomyocytes. **A)** Experimental design. Cardiomyocytes prepared from fl/fl and -/- hearts at the 6 months (180 d) time point were exposed to a physiological stress protocol by increasing the electrical field stimulation from 0.5 Hz to 5 Hz during superfusion with the β-adrenergic receptor agonist isoprenaline (Iso) (30 nM). **B)** Diastolic and systolic sarcomere length. fl/fl n=30-32/3; -/- n=34-45/5 **C)** Calcium transient levels. fl/fl n=69-70/3; -/- n=59-60/5 **D)** Time to peak of sarcomere shortening (TTP) and **E)** re-lengthening time (RT) until 50% and 90% of resting length are reached during the stress protocol. **F)** NAD(P)H/FAD ratio plotted over the time period of the stress protocol. n=27/3 fl/fl, n=44/5 -/- **G)** The mitochondrial membrane potential (ΔΨm) was measured with the fluorescent indicator TMRM in the absence (Max, beginning of protocol) and in the presence (Min, end of protocol) of the mitochondrial uncoupler FCCP and the complex V inhibitor oligomycin. The resulting delta was then calculated in order to assess the magnitude of the ΔΨm. n=60/3 per group **H)** Reactive oxygene species (ROS) accumulation in fl/fl and -/- cardiomyocytes. Prior to the stress protocol cells were stained with the ROS indicator DCF and DCF fluorescence was recorded during the protocol. n=45/3 fl/fl, n=47/3 -/- **I)** H_2_O_2_ was superfused at the end of the protocol and DCF-levels were recorded. **(B-E)** 0.5 -: 0,5 Hz, without isoprenaline; 0.5 +: 0.5 Hz, with isoprenaline; 5 +: 5 Hz, with isoprenaline; W/O +/-: washout phase. Data is shown as mean with standard error of the mean, *=p<0.05, **=p<0.01, ***=p<0.001; two-way ANOVA with Bonferroni post-hoc test. N-numbers presented as numbers of cells /numbers of mice.

### Single-nucleus multiome analyses reveal metabolic and contractile gene programs in Kdm6a-/- cardiomyocytes

To gain insight into the regulatory consequences of *Kdm6a* inactivation, we performed single-nucleus multiome profiling of left ventricles (LVs) from two Kdm6afl/fl and two Kdm6a-/- mice six months after tamoxifen treatment (Fig.5A). Nuclei passing initial quality control (500 < nCount_RNA < 25,000, percent mitochondrial reads < 20%, 500 < nCount_ATAC < 100,000, nucleosome signal < 2, TSS enrichment > 1) were retained. Doublets were identified per sample from the RNA counts using scDblFinder and excluded (5.7–10.2% per sample). Three clusters lacking a coherent cell-type signature (327 nuclei total) were additionally removed. Final singlet counts: fl/fl1 = 4,200; fl/fl2 = 2,585; -/-1 = 4,533; -/-2 = 5,702 (total: 17,020 nuclei; Fig. S5A, B). Uniform Manifold Approximation and Projection (UMAP) and clustering were computed from SCTransform-normalised RNA counts. Clusters were annotated based on expression of canonical cell type marker genes (Wolfien *et al*, 2020), yielding 11 distinct cardiac cell populations: cardiomyocytes, pericytes, endocardial cells, endothelial cells, lymphatic endothelial cells, smooth muscle cells, fibroblasts, glial cells, macrophages, B-cells, and T-cells (Fig. 5B, Fig. S5C).

**Fig.5:**
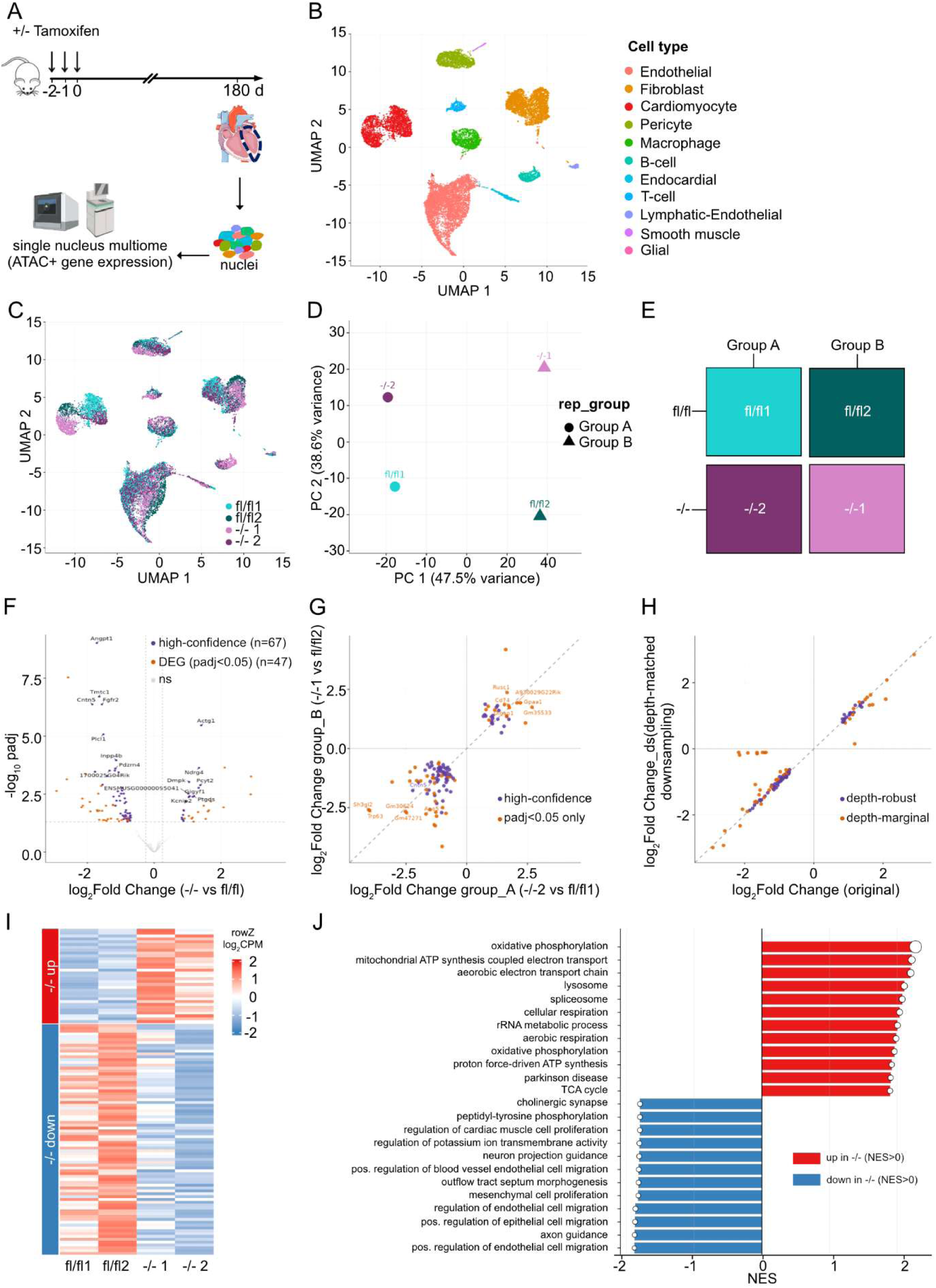
Cellular landscape of cardiomyocyte-specific *Kdm6a* deletion in left ventricles (LVs). **A)** Experimental design. Ventricular tissue was harvested at the 6 months (180 d) time point from n = 2 Kdm6a-/-(-/-1, -/-2) and n = 2 Kdm6a fl/fl control (fl/fl1, fl/fl2) mice and processed for single-nucleus multiome (paired snRNA-seq and snATAC-seq) profiling on the 10x Genomics platform. **B)** Weighted-nearest-neighbour (WNN) UMAP embedding of 17020 nuclei from all four samples combined, coloured by annotated cell type. Cardiomyocytes; endocardial, vascular endothelial, fibroblast, mural (pericyte/smooth muscle), and immune (macrophage, T-cell, B-cell) populations are resolved as distinct clusters. **C)** Same UMAP as in **(B)**, coloured by sample of origin. Samples mix broadly across cell types, indicating that cell type identity rather than sample-level technical variation dominates the embedding. **D)** Principal component analysis of cardiomyocyte pseudobulk expression profiles from the four samples (-/-1, -/-2, fl/fl1, fl/fl2). PC1 separates samples along an axis orthogonal to genotype, grouping {fl/fl1, -/-2} versus {fl/fl2, -/-1} (rep_group axis; R² between PC1 (47.5% of variance) and rep_group = 0.998, R² between PC1 and genotype ≈ 0). PC2 (38.6% of variance) separates -/- from floxed control samples (R² between PC2 and genotype = 0.942). **E)** Schematic of the crossed sample design. The rep_group covariate (capturing the PC1 axis from panel A) is balanced across genotype: each rep_group contains one KO and one floxed control mouse ({fl/fl1, -/-2} and {fl/fl2, -/-1}). Because rep_group and genotype are non-collinear, both can be included as covariates in a linear model (∼ rep_group + genotype), allowing the rep_group axis to be statistically removed when estimating genotype effects. **F)** Pseudobulk differential expression analysis of cardiomyocytes between -/- and fl/fl control samples, modelled as ∼ rep_group + genotype in DESeq2. Volcano plot shows log2fold change (-/- vs fl/fl, x-axis) versus −log10Benjamini-Hochberg-adjusted P-value (y-axis). Genes passing adjusted P < 0.05 and |log2FC| > 1 are coloured orange; high-confidence DEGs passing all robustness filters in panels **G-H** are highlighted in purple. **G)** Per-pair concordance of the genotype effect. For each gene, log2fold change estimated within pair A (-/-2 vs fl/fl1) is plotted against log2fold change estimated within pair B (-/-1 vs fl/fl2). The strong positive correlation across all DEGs (Pearson r = 0.85) and the predominance of points in the upper-right and lower-left quadrants indicate that the genotype effect reproduces in direction and magnitude across both replicate pairs, rather than being driven by one mouse pair alone. **H)** Depth-matched robustness gating. To rule out the contribution of per-sample sequencing-depth differences to DEG calls, pseudobulk counts were downsampled to a common depth and DESeq2 was re-run. Per-gene log2fold change in the original analysis (x-axis) is plotted against log2fold change in the depth-matched analysis (y-axis). DEGs whose direction and magnitude are preserved after depth matching constitute the “high-confidence” set (67 of 113 DEGs retained; LFC concordance for retained genes: r = 0.93). Total DEGs: 18 up in -/-, 49 down in -/-. Selected high-confidence DEGs are labelled. **I)** Expression heatmap of high-confidence DEGs across the four mice. Rows: high-confidence DEGs, z-scored per row. Columns: samples, ordered by genotype (fl/fl1, fl/fl2, -/-1, -/-2). Row-side annotation indicates direction of regulation (-/- up: red; -/- down: blue). **J)** Top GO Biological Process terms enriched among -/--up and -/--down genes by GSEA. Bars (or dots) show normalized enrichment score (NES); colour indicates direction of enrichment (-/--up: red; fl/fldown: blue); size of dot indicates −log_10_Padj. -/--up terms are dominated by oxidative metabolism (aerobic respiration, mitochondrial ATP synthesis, TCA cycle,) along with translation and RNA processing programs. -/--down terms are dominated by developmental programs (morphogenesis, cell adhesion, Wnt signalling,), consistent with KDM6A’s established role as an activator of developmental gene programs. Top 12 terms per direction shown; full results in Table S1.

Analysis of reads spanning deleted exon 3 in *Kdm6a*-deficient cardiomyocytes revealed an approximate 50% reduction in exon-containing transcripts, indicating incomplete recombination and therefore partial deletion of *Kdm6a* within the cardiomyocyte population following tamoxifen treatment (Fig.S5D).

Visualization of sample origin on the UMAP embedding revealed substantial sample-specific heterogeneity within the cardiomyocyte compartment (Fig.5C). Specifically, fl/fl sample 1 (fl/fl1) clustered together with -/- sample 2 (-/-2), whereas fl/fl sample 2 (fl/fl2) clustered together with -/- sample 1 (-/-1). This clustering pattern suggests that genotype is not the primary driver of cardiomyocyte subcluster separation. Instead, an unidentified technical or biological factor appears to contribute more strongly to the observed variation.

To account for this source of variation, we employed a crossed-design pseudobulk analysis (Fig.5D,E). Principal component analysis (PCA) of cardiomyocyte pseudobulk expression profiles revealed that PC1 separated samples according to an axis independent of genotype, grouping fl/fl1 with -/-2 (rep_group A) and fl/fl2 with -/-1 (rep_group B) (Fig.5D, left). In contrast, PC2 separated *Kdm6a*-deficient and control samples (Fig.5D, right). These findings indicate that the dominant source of variation reflects an unidentified covariate that is balanced across genotypes rather than confounded with them, while genotype represents the second-largest identifiable contributor to transcriptional variance.

The schematic representation of the study design (Fig.5E) illustrates that the rep_group covariate, which captures the PC1-associated variation, is balanced across the two genotypes. Because rep_group and genotype are non-collinear, both variables can be incorporated into a linear model (∼ rep_group + genotype), allowing the rep_group-associated variation to be statistically controlled while testing for genotype-dependent effects.

Applying this model, we identified genes that were differentially expressed between Kdm6afl/fl and Kdm6a-/- cardiomyocytes. These results are summarized in the volcano plot shown in Fig. 5F. Genes meeting the significance thresholds of adjusted P < 0.05 are highlighted in orange.

To further assess robustness, we performed per-pair genotype concordance analysis (Fig. 5G) and depth-matched robustness testing (Fig. 5H). Of 114 DEGs (padj < 0.05) identified in the full pseudobulk DESeq2 model (Table S1), 67 passed both robustness criteria (depth-matched significance and per-pair concordance; 18 up in -/-, 49 down in -/-) and are referred to as the high-confidence set (highlighted in purple in Fig. 5F). A heatmap showing the relative expression levels of these genes across individual samples is presented in Fig.5I.

Among the upregulated genes, several have previously been associated with cardiomyopathy, including *Slc2a4*, *Ctsd*, and *Cpt1b*. In contrast, many downregulated genes, including *Chrm2*, *Angpt1*, *Lama2*, *Pdgfc*, *Efna5*, *Fgfr2*, *Itga9*, *Creb5*, *Gnao1*, *Kcnj3*, and *Pla2g4e*, participate in signaling pathways linked to cardiomyocyte homeostasis, including PI3K-AKT, Rap1, MAPK, and estrogen signaling pathways. Additionally, genes associated with signaling and electrophysiology such as *Kcnq1*, *Kcnj3*, *Chrm2*, *Fyn*, *Rgs6*, *Plcl1*, and *Ncald* are also downregulated in Kdm6a-/- cardiomyocytes (Table S1).

To identify biological processes associated with *Kdm6a* inactivation, we performed GSEA using all genes ranked according to differential expression statistics and queried Gene Ontology Biological Process terms (Fig.5J). This search retrieved GO terms that were linked to oxidative metabolism (aerobic respiration, mitochondrial ATP synthesis, TCA cycle) along with translation and RNA processing for genes that were upregulated in Kdm6a-/- cardiomyocytes. Additionally, terms such as cardiac muscle contraction, striated muscle contraction, and sarcomere organization were primarily connected to genes that were upregulated in Kdm6a-/- cardiomyocytes, albeit with lower statistical confidence (Fig.S6). In contrast, terms linked to developmental programs (morphogenesis, cell adhesion, Wnt signaling) were associated with downregulated genes in Kdm6a-/- cardiomyocytes (Fig.5J) consistent with previous studies implicating KDM6A in the activation of developmental transcriptional programs in the heart (Lee *et al*., 2012). Together, these data indicate that despite limited measurable changes in mitochondrial respiratory capacity *Kdm6a* inactivation in adult cardiomyocytes is associated with the upregulation of oxidative metabolism-associated genes and a more modest induction of contractile and sarcomeric gene expression, accompanied by suppression of developmental signalling pathways.

### Chromatin accessibility analyses point to a MEF2-regulatory program in Kdm6a-**/- cardiomyocytes**

To gain insight into the regulatory mechanisms underlying the transcriptional changes observed in Kdm6a-/- cardiomyocytes, we next analysed the ATAC-seq data generated as part of the multiome experiment. ATAC UMAP embedding of cardiomyocyte nuclei from all four samples (fl/fl1, fl/fl2, -/-1 and -/-2) showed that the samples mixed broadly across the embedding with no obvious formation of subgroups encompassing genotypes or rep_group (Fig.6A). Latent semantic indexing (LSI) embedding of rep_group and genotype indicated that neither covariate explains a meaningful fraction of accessible variance (Fig.6B). Furthermore, pseudobulk differential accessibility analysis of ATAC peaks between -/- and fl/fl control samples revealed no statistically robust differential accessibility at the pseudobulk level (Fig.6C). Not being able to identify differential peaks in the ATAC-seq analyses may be due to non-existing changes to chromatin accessibility upon *Kdm6a* inactivation. Alternatively, assay-sensitivity could have been too low to detect differences in chromatin structure. Because single-peak tests can be underpowered for detecting coordinated small changes in peak accessibility, we next asked whether aggregating accessibility information at transcription-factor binding motifs across cis-regulatory regions linked to differentially expressed genes would reveal a signal that single-peak tests could not. We therefore performed motif enrichment analysis across co-accessibility networks generated using the Cicero tool at four thresholds (0.10, 0.15, 0.25 and 0.80). This analysis identified MEF2-family motifs as the top-ranked enrichment among co-accessible peaks linked to genes up-regulated in Kdm6a-/- cardiomyocytes. Using the marginal DEG set (padj < 0.05, 24 up-in-KO genes with linked peaks), the Mef2b motif reached statistical significance at a co-accessibility threshold of 0.10 (OR = 8.8, Fisher’s exact P = 6.5 × 10⁻⁵, Benjamini-Hochberg padj = 0.025), with the Mef2d motif at trend level (padj = 0.058). Restricting the foreground to the 67 high-confidence DEGs reduced power (14 up-in-KO genes with linked peaks) and the same ranking was recovered at trend level (Mef2b padj = 0.096, Mef2d padj = 0.18) (Fig. 6D, Fig. S7A). In contrast, no significant motive enrichment was identified for genes that were expressed at lower levels in -/- cardiomyocytes (Fig.S7B,C). Given the substantial similarity among DNA-binding motifs of MEF2 family members (Fig.6E), these results were interpreted at the MEF2-family level rather than being assigned to individual paralogues. MEF2 enrichment was most evident at the lower 0.10 co-accessibility threshold and diminished at more stringent thresholds. We focused the Fisher´s exact test for motif enrichment to analyse either only differentially up- or down-regulated genes (-/- vs fl/fl) and found that MEF2 family motifs showed direction-specific trend enrichment to be present only in cis-regulatory regions of up-regulated genes (Fig.6F).

**Fig.6:**
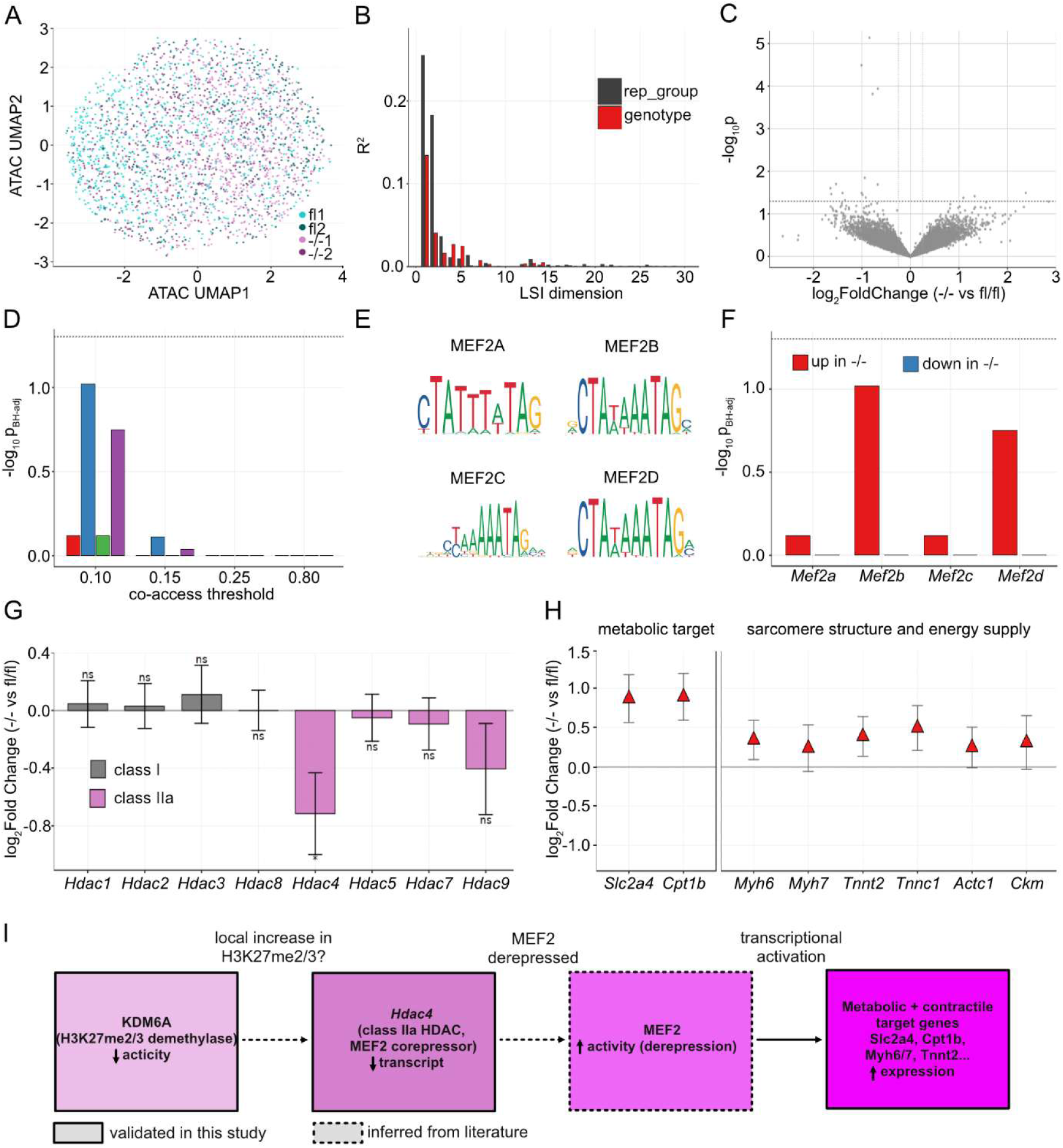
Single cell chromatin accessibility analysis and integrated analysis of epigenetic regulators in Kdm6a -/- cardiomyocytes. **A)** ATAC UMAP embedding of cardiomyocyte nuclei from all four samples, derived from latent semantic indexing (LSI) of the consensus peak matrix and UMAP projection. Nuclei are coloured by sample of origin (fl/fl1, fl/fl2, -/-1, -/-2). Samples mix broadly across the embedding with no visible structure attributable to genotype or to the rep_group axis identified in the RNA modality (Fig. 5D), indicating that the chromatin accessibility profile of cardiomyocytes is largely uniform across the four mice. **B)** Variance in the ATAC LSI embedding explained by rep_group and genotype, per Latent semantic indexing (LSI) dimension. R² values from linear regression of each LSI component on rep_group (grey) or genotype (red) are shown across the top 30 LSI dimensions. Mean R² across all dimensions: rep_group = 0.02, genotype = 0.01, indicating that neither covariate explains a meaningful fraction of accessibility variance. For comparison, RNA PC1 R²(rep_group) = 0.998 at the pseudobulk level (Fig. 5D)— the rep_group axis that dominates the transcriptional embedding is essentially absent in the chromatin accessibility embedding. **C)** Pseudobulk differential accessibility analysis of cardiomyocyte peaks between KO and floxed control samples, modelled as ∼ rep_group + genotype in DESeq2. Volcano plot shows log_2_fold change (-/- vs fl, x-axis) versus −log_10_raw *P*-value (y-axis); dashed line indicates nominal *P* = 0.05. Of [20,483] tested peaks, zero pass Benjamini-Hochberg-adjusted *P* < 0.05. At Pearson *r* = −0.06 (*P* = 0.088), there is no statistically robust differential accessibility at the pseudobulk level despite a weak directional consistency. **D)** Motif enrichment in -/- up DEG cis-regulatory regions across co-access thresholds 0.10–0.80. MEF2-family motifs (Mef2b PWM BH-significant; Mef2d PWM borderline) — family-level interpretation due to paralog motif similarity. Show motif logos as inset to make the family-level point clear. **E)** Matrix profiles for MEF2 family binding motifs **F)** Direction-specificity of MEF2-family motif enrichment in -/- up vs -/- down DEGs, showing the signal is direction-specific. **G)** Transcript abundance change (log2FC and padj from pseudobulk DESeq2) of class II HDACs. Hdac4 BH-significant down; Hdac9 trending. Other Class II HDACs unchanged. Also, Class I HDACs show no change in transcript abundance. **H)** Transcript-level changes across three functional modules. Each triangle = one gene; shape encodes expected direction (▴ = up in -/-, ▾ = down in -/-); fill encodes whether the observed log2Fold Change aligns with the expected direction. Class IIa HDACs (*Hdac4* / *Hdac9*) decrease; canonical MEF2/ERR/PPAR metabolic targets (*Slc2a4* / *Cpt1b*) and a sarcomere panel (*Myh6 / Myh7 / Tnnt2 / Tnnc1 / Actc1 / Ckm*) increase consistent with the model. Error bars = lfcSE from pseudobulk DESeq2 (∼rep_group + group_id, n=4 mice). All 10 panel genes track the expected mechanism direction. **I)** Summary of proposed mechanism.

MEF2 transcription factors themselves were not differentially upregulated at the transcript level in Kdm6a-/- cardiomyocytes (Table S1). This is consistent with the well-established mode of MEF2 regulation, which occurs primarily at the level of MEF2 activity via post-translational modification and interaction with class IIa histone deacetylases (HDACs) (see below), rather than at the level of MEF2 transcript abundance.

A search for known MEF2 cofactors revealed reduced expression of the class IIa Hdac4 in Kdm6a-/- cardiomyocytes (log2FC = -0.72, padj = 0.042). Hdac4 passes nominal DESeq2 significance but was excluded from the high-confidence set because its downsampled mean expression level fell below the independent-filtering threshold in the depth-matched analysis, rather than because its effect direction or magnitude changed. We therefore included it here as a candidate finding consistent with the proposed mechanism. Hdac4 is- a well-established MEF2 co-repressor in cardiac muscle (Backs *et al*, 2011; Miska *et al*, 1999; Zhang *et al*, 2002). As other class IIa HDACs (HDAC5, 7, and 9) share MEF2 co-repressor activity (Lemercier *et al*, 2000; McKinsey *et al*, 2000; Sparrow *et al*, 1999; Zhang *et al*., 2002) and could partially compensate for HDAC4 loss, we also examined their expression. HDAC9 also trended towards reduced expression, whereas class I HDACs (HDAC1, 2, 3, 8), which do not repress MEF2, did not show a similar trend (Fig. 6G).

Beyond their established role as MEF2 corepressors, class IIa HDACs have been implicated in suppression of oxidative-metabolism gene programs, in part through repression of MEF2- and PGC1α-dependent transcriptional networks that converge on downstream regulators such as ERRα (Cohen *et al*, 2015). We therefore examined the expression of established ESRRA/PGC1 network genes including *Ppargc1a*, *Ppargc1b*, *Nrf1*, *Tfam* and *Gabpa*. In contrast to the MEF2-associated gene signature, none of these genes showed significantly increased expression in Kdm6a-/- cardiomyocytes (Fig.S7D). These data argue against broad activation of an ESRRA-dependent mitochondrial biogenesis program and instead point to MEF2-driven activation as the more parsimonious explanation, consistent with the direction-specific MEF2 motif enrichment (Fig.6F).

In agreement with this notion, expression of direct MEF2 metabolic target genes such as *Slc2a4* (*Glut4*) and *Cpt1b* were significantly higher in Kdm6a-/- cardiomyocytes. Additionally, sarcomere structure and energy supply associated genes (*Myh6*, *Myh7*, *Tnnt2*, *Tnnc1*, *Actc1* and *Ckm*) trended towards higher expression (Fig.6H). Taken together, our results are compatible with a model in which KDM6A contributes to the maintenance of HDAC4 expression in cardiomyocytes. Loss of KDM6A is associated with reduced HDAC4 transcript levels, which we propose relieves class IIa HDAC-mediated repression of MEF2 activity, and thereby favour MEF2-dependent activation of metabolic and contractile gene programs (Fig.6I). Direct validation of this model, including chromatin-level analysis of KDM6A action at the *Hdac4* locus and functional testing of HDAC4-MEF2 interaction in this system, remains to be established.

## Discussion

In this study we employed a system that allows the conditional inactivation of *Kdm6a* expression in cardiomyocytes of adult mouse hearts. *Kdm6a* inactivation leads to no structural changes of the heart during a 6-month period. In contrast, an even improved systolic function was observed. The observation of enhanced systolic performance following *Kdm6a* inactivation was unexpected given the established role of KDM6A in cardiac development and congenital heart disease. These findings suggest that the functions of KDM6A in the adult heart may differ fundamentally from its developmental roles. The absence of differences in heart weight, fibrosis, or cardiomyocyte size indicates that the functional phenotype arises from changes in cardiomyocyte physiology rather than overt structural remodeling of the myocardium.

Our single nucleus analyses showed that we reached an approximately 50% deletion of *Kdm6a* in cardiomyocytes without alterations in its expression in all other cell types of the heart. Therefore, our analyses describe the consequences of a partial loss of Kdm6a function rather than the phenotype of a complete *Kdm6a* knockout. Possible explanations for the relatively low recombination efficiency may lie in an incomplete Cre-activation. As previous studies have reported transient cardiomyopathy, fibrosis, DNA damage responses, and altered expression of metabolic and calcium-handling genes following activation of the αMHC-Mer-Cre-Mer system, particularly when high tamoxifen doses were used (Bersell *et al*, 2013; Koitabashi *et al*, 2009; Lexow *et al*, 2013) we followed the recommendations by Bersell and colleagues (Bersell *et al*., 2013) in our study and administered the recommended low dose of tamoxifen for Cre activation. This low dose treatment-regimen may be responsible for the partial *Kdm6a* deletion. Importantly, we did not observe changes in tamoxifen-treated Mer-Cre-Mer control mice, indicating that the physiological and transcriptional alterations reported here are attributable to *Kdm6a* inactivation rather than tamoxifen treatment or Mer-Cre-Mer activation. Moreover, it is important to note that all reported results were from female mice only as we observed off-target effects of tamoxifen in our male mice that precluded their use for studying the role of the X-chromosomal encoded gene in adult cardiomyocytes of male mice.

Studies analysing the role of KDM6A during murine development found that the deletion of *Kdm6a* leads to a detrimental effect on heart development (Lee *et al*., 2012). This effect is likely due to the loss of KDM6As function as a coactivator for cardiac transcription factors such as Nkx2.5, GATA4 and TBX5 and the lack of interaction with enhancers of cardiac genes upon *Kdm6a* deletion in the developing embryo. In agreement with a role of KDM6A in heart development, KDM6A haploinsufficiency has been identified as the cause of Kabuki syndrome (KS) which is associated with congenital heart disease (Lederer *et al*., 2012). To what extent the molecular mechanisms underlying congenital heart defects in KS overlap with those observed in the mouse model remains unknown.

Our own analyses of the adult heart show down-regulation of genes that are associated with a broader range of signalling networks such as cell-cell communication, tissue morphogenesis, and cardiovascular patterning which all play a role in the developing heart. Although developmental transcription programs are generally downregulated during cardiomyocyte differentiation (Quaife-Ryan *et al*, 2017) the regulatory networks controlled by KDM6A during development may therefore in part be reused in adult life and as such, be part of signalling pathways that are continuously required for communication with other cell types such as endothelial cells, fibroblasts, neural cells, or immune cells within the heart. To what extent this continuous use of developmental networks may also be involved in the regulation of fetal genes that are expressed in response to stress such as pressure overload, or heart failure (Ames *et al*, 2013; Barth *et al*, 2011; D’Antonio *et al*, 2022; Liu *et al*, 2015; Mehdiabadi *et al*, 2022; Spurrell *et al*, 2022) is so far not known and should be analysed in the future. Our transcriptomic analyses show an increased expression of genes with a strong association to oxidative metabolism and the tricarboxylic acid (TCA) cycle. This observation at the transcriptomic level is somewhat in contrast to our findings from either isolated cardiac mitochondria or cardiomyocytes. The physiologic data from cardiomyocytes show faster contraction-relaxation kinetics in stressed and in unstressed cells and significantly reduced Ca^2+^ levels in stressed cells. These findings suggest alterations in excitation-contraction coupling rather than overt changes in myofilament calcium sensitivity and may hint towards a β-adrenergic pre activation of the cells. In agreement with this notion our transcriptomic data indicate higher expression of sarcomere structure-associated genes. None of the classic Ca^2+^ handling genes like *Atp2a2*, *Ryr2* or *Cacna1* are downregulated. However, we do find genes that are associated with signaling and electrophysiology to be significantly downregulated in Kdm6a-/- cardiomyocytes. Together these data are consistent with a function of KDM6A in maintaining a signaling/electrophysiological gene network that supports normal Ca^2+^ cycling, rather than directly regulating the canonical SR Ca^2+^ handling machinery. The disturbed relationship between intracellular Ca^2+^ levels and contractile performance may contribute to the increased ROS accumulation observed in Kdm6a-deficient cardiomyocytes, although the mechanistic connection remains unclear. In isolated mitochondria we observed a mildly reduced membrane potential when PMG-succinate was provided as energy source. Reduced mitochondrial membrane potential may contribute to altered mitochondrial redox homeostasis and increased ROS production or the lower antioxidant capacity. It is, however, rather unlikely that the observed low changes in mitochondrial membrane potential fully account for the strongly reduced antioxidant capacity of Kdm6a-/- cardiomyocytes. The relationship between increased oxidative-metabolism-associated gene expression and enhanced susceptibility to ROS accumulation remains unclear. In this context, the observed activation of oxidative metabolic gene programs may be indicative of a compensatory response rather than representing evidence of enhanced mitochondrial performance. Notably, many of the mitochondrial phenotypes became apparent under experimental stress conditions only. Because the transcriptomic and in vivo physiological analyses were performed under basal conditions, the impact of *Kdm6a* inactivation may be underestimated during chronic cardiac stress. Future studies employing pressure overload, hypertension or aging models will therefore be important to determine whether KDM6A contributes to long-term adaptation of the myocardium.

Although the physiological consequences of *Kdm6a* inactivation were relatively modest, the transcriptomic analyses revealed a coherent upregulation of oxidative metabolism- and contractility-associated gene programs. This raised the question of whether these transcriptional changes are governed by a common upstream regulatory mechanism. We therefore set out to use an integrative approach to analyze gene expression and chromatin accessibility data. Although we observed transcriptional changes our analyses did not retrieve differentially accessible regions (DAR) between Kdm6a-/- and Kdm6afl/fl control samples. The lack of DAR does not exclude chromatin-mediated regulation by KDM6A. Increasing evidence indicates that transcriptional responses can occur without detectable alterations in chromatin accessibility, particularly when regulatory regions are already accessible and changes primarily affect transcription-factor occupancy, co-regulator recruitment, or enhancer activity rather than chromatin opening itself. Thus KDM6A-dependent transcriptional regulation may be mediated through changes in regulatory states that are not readily detected by peak-based ATAC-seq analyses (Kiani *et al*, 2022; Klemm *et al*, 2019; Louise Smith *et al*, 2022). Although we were unable to identify DARs in our ATAC-seq analyses we did find an enrichment of MEF2 motifs in regulatory regions of genes that were expressed at higher levels in Kdm6a-/- cardiomyocytes. Moreover, our transcriptomic analyses identified *Hdac4* as one of the genes that were expressed at significantly lower levels. HDAC4 is one of the best-characterized cardiac class IIa HDACs and functions as a signal-responsive corepressor of MEF2 transcription factors through direct physical interaction and repression of MEF2-dependent transcriptional programs (Backs *et al*., 2011; Miska *et al*., 1999; Zhang *et al*., 2002). In addition to repressing MEF2-dependent transcription, class IIa HDACs have been implicated in the control of oxidative metabolism-associated gene programs, including transcriptional networks involving ERRα and PPARα (reviewed in (Weeks & Avkiran, 2015)). Regulation of *Hdac4* expression by KDM6A has to our knowledge so far not been reported. It is unclear whether KDM6A affects *Hdac4* expression directly or indirectly. Further work is therefore needed to address the regulatory circuitry at the basis of the reduced *Hdac4* expression upon *Kdm6a* inactivation. Together, these observations are in agreement with a model in which partial loss of KDM6A reduces *Hdac4* expression, thereby relieving repression of MEF-2 dependent transcriptional programmes that promote oxidative-metabolism- and contractility-associated gene expression.

Considering the growing attention that therapeutic modulation of chromatin-regulatory pathways receives in connection to the treatment of heart diseases (reviewed in (Deogharia & Gurha, 2024; El-Osta, 2026)), the observation that partial loss of Kdm6a is compatible with preserved cardiac homeostasis and even enhanced systolic function is of potential interest. Unlike developmental Kdm6a deficiency, which causes severe cardiac malformations, partial inactivation of Kdm6a in the adult heart produced no overt pathological remodeling, suggesting that modulation of KDM6A-dependent pathways may warrant further investigation as a potential therapeutic strategy. However, pharmacological inhibition of KDM6A and genetic inactivation are not equivalent. Specifically, it is not clear if the demethylase activity of KDM6A is important for the observed effects on the adult heart upon *Kdm6a* inactivation, particularly, because our analyses did not detect changes in global H3K27me3 levels. Previous work on the role of KDM6A during development has also shown that inactivation of the KDM6A demethylase activity only partially accounts for the observed changes on the expression of developmental genes (Morales Torres *et al*, 2013). These observations are consistent with growing evidence that many KDM6A functions are independent of global H3K27me3 demethylation and instead involve scaffold functions or participation in COMPASS-like chromatin regulatory complexes. Therefore, more work is needed to precisely decipher the contribution of the druggable KDM6A demethylase activity. Taken together, our findings highlight the context-dependent functions of KDM6A in the heart. Whereas KDM6A contributes to transcriptional programs required for normal cardiac development, partial loss of KDM6A in adult cardiomyocytes does not induce major structural abnormalities and instead leads to specific changes in gene expression and cardiac physiology.

## Materials and Methods

### Animal experimentation

For conditional mutagenesis, mice carrying the floxed *Kdm6a* construct (*Kdm6a^fl/fl^*) (Huppertz *et al*., 2021) were bred with αMHC MER-Cre-MER transgenic mice (Sohal *et al*, 2001) that express the tamoxifen-inducible Cre-recombinase under control of the cardiomyocyte-specific *αMHC* promoter. For induction of *Kdm6a* knockout, 6-10 weeks old *Kdm6a^fl/fl,αMHCMer-Cre-MER^* mice were intraperitoneally (i.p.) injected with tamoxifen (30µg/g body weight) on 3 consecutive days to generate *Kdm6a*^-/-^*^, αMHCMer-Cre-MER^* mice. Control mice were treated with vehicle only. All mice were kept under specific pathogen-free conditions in the animal facility of the ZEMM or in the animal facility of the Comprehensive Heart Failure Center Würzburg (CHFC), University of Würzburg. Mice were sacrificed and analyzed at the indicated time points post treatment. Mice were sacrificed and analyzed at the indicated time points post treatment. All animal experiments were approved by the relevant local authorities (Az.: RUF-55.2.2-2532.2-866) and conducted in accordance with the guidelines of the German Animal Welfare Act (Tierschutzgesetz).

### Total RNA isolation from heart tissue and RT-PCR analyses

Primer sequences:

KDM6A Exon3 for: CTGAAGGGAAAGTGGAGTCTG

KDM6A Exon3 rev: TCGACATAAAGCACCTCCTG

KDM6B for: GGAAGCCACAGCTACAGGAG

KDM6B rev: CCACCAGGAACCAGTCAAGT

UTY for: ATAGTGTCCAGACAGCTTCA

UTY rev: GAGGTAGGAATACGTAAGAA

### SDS-PAGE and Western blot

For the analysis of proteins by Western blot, tissue pieces were lysed in 2x Lämmli buffer. The samples were ground using Ultra-Turrax and then heated at 95° C for 10 min. The supernatants were loaded on a 12 % SDS gel to separate the proteins. After electrophoresis, the proteins were transferred to a nitrocellulose membrane. To block unspecific binding sites, the membrane was incubated for 30 min in PBS with 0.05 % Tween (PBS-T) and 5 % skimmed milk powder. The specific primary antibody was then bound in PBS-T with 5 % skimmed milk overnight at 4° C. After washing three times in PBS-T, the horseradish peroxidase (HRP)-conjugated secondary antibody was bound in PBS-T with 5 % skimmed milk for 1 h at room temperature. After three further washing steps, the specific protein bands were detected using the ECL Super-Signal West Femto (Thermo Fischer Scientific) Western Blotting Detection Reagent in the ChemiDoc XRS (Biorad) low light imager. Densitometric quantification of the protein bands was performed using ImageJ software (). For further use of the membranes, the bound antibodies were removed by incubation in 0.1N NaOH for 10 minutes at room temperature.

### Isolation of Mitochondria

Hearts were washed in isolation solution (IS) and the atria and non-myocardium tissue were removed from the ventricles. The ventricles were then transferred to tubes containing 500 µl of IS with 4% BSA and 0.16 mg/ml proteinase and minced with scissors. Following this, the samples were transferred to a 5 ml homogenizer and manually homogenized in two steps for 7 min each. Following the initial homogenisation step, an additional 500 µl of IS with 4% BSA and 0.16 mg/ml proteinase were added. The minced tissue was transferred back to tubes and was centrifuged for 5 min (400g, 4 °C). The supernatant was transferred to a new tube and the pellet was frozen at -80°C. After centrifugation of the supernatant for another 10 min (7700g, 4°C), the supernatant containing the cytosolic fraction was removed and frozen at -80°C. The pellet containing the mitochondrial fraction was washed by carefully resuspending it in 700 µl Mitochondrial Suspension Solution (MSS), addition of another 700 µl of MSS and centrifugation for 10 min (7700g, 4°C). This washing step was performed twice and the pellet was finally resuspended in 100 µl MSS. Mitochondrial protein concentrations were determined according to the Lowry protein assay (Lowry et al., 1951). 2 µl of the resuspended mitochondrial solution was diluted in 18 µl of ddH2O. Afterwards 100 µl of Protein Assay Reagent A and 800 µl of Protein Assay Reagent B (DC Protein Assay, Bio-Rad) were added and the mixture was incubated for 20 min at room temperature. The absorbance was measured at 750 nm against an empty value and the concentrations were calculated using a calibration curve.

### Respirometry and membrane potential Assays

Mitochondrial oxygen consumption and mitochondrial membrane potential of isolated mitochondria were measured. The measurements were conducted with 200 µg of isolated mitochondria in 2 ml of respiration buffer. Respiratory capacity of the mitochondria was measured polarographically at 37 °C using Oroboros respirometry in a closed chamber (O2k, Oroboros Instruments). To measure the respiratory capacity in the presence of pyruvate, malate and additional glutamate (PMG), 5 mM sodium pyruvate and 5 mM sodium malate were added to the chamber to induce state 2 respiration. Afterwards, state 3 respiration was measured by addition of ADP in increasing concentrations (70 µM, 200 µM, 700 µM and 1 mM) and 5 mM K-glutamate was added as an additional substrate. State 4 respiration was induced by addition of 0.5 µM rotenone, an inhibitor of Complex I of the respiratory chain and 10 mM succinate as a Complex II substrate. State 4 respiration was induced by addition of 1.2 µM oligomycin, an inhibitor of Complex V of the respiratory chain. A similar protocol was employed to measure the respiratory capacity with fatty acids (FA) as substrates. This measurement was conducted with 200 µg of isolated mitochondria in 2 ml of respiration buffer containing 1 mg/ml BSA. State 2 respiration was induced by addition of 1 mM carnitine, 3 mM malate, 10 µM palmitoyl-CoA and 10 µM oleoyl-carnitine. Following the induction of state 3 respiration with increasing concentrations of ADP (70 µM, 200 µM, 700 µM and 1 mM), state 4 was simulated by addition of 1.2 µM oligomycin. Finally, 12.5 µM DNP was added five to seven times until a plateau was reached (state3u). Mitochondrial membrane potential was measured in parallel to respiration with 1µM TMRM, a fluorescent reporter of ΔΨm.

### Cryoembedding and -sectioning

Tissue was embedded in Tissue-Tek® O.C.T.™ Compound (Sakura Finetek Europe, Alphen aan den Rijn, The Netherlands) for cryosectioning and rapidly frozen on dry ice using isopentane. Embedded tissue was stored at -80°C until further usage. For sectioning, tissue was mounted onto the cryostat chuck and sectioned into 15 µm thick slices with a cryostat microtome (CM1850; Leica Biosystems, Wetzlar, Germany). Sections were transferred to Superfrost™ slides (Thermo Fisher), dried for 1h at room temperature and stored at -20°C until staining.

### Hematoxylin & Eosin (H&E) staining

Cryosections were thawed and fixed in 4% paraformaldehyde solution (PFA) for 30 min. Afterwards, they were washed with dH_2_O and incubated in Mayer’s 0.1% hematoxylin solution (Morphisto, Offenbach, Germany) for 10 min. Sections were blued with running tab water for 10 min, washed with dH_2_O and counterstained in a 0.3% solution of eosin Y (Morphisto) for 5 min. After washing with dH_2_O twice, dehydration in an ascending ethanol series was performed (75%, 99%, 99%) and sections were incubated for 5 min each in ethanol/xylol 1:1, xylol and rotihistol twice (ROTI-Histol; Carl Roth, Karlsruhe, Germany). Sections were sealed with coverslips using Entellan™ (Merck, Darmstadt, Germany) for subsequent examination under the light microscope (Axioskop 2 plus, Carl Zeiss Microscopy, Jena, Germany).

### Wheat Germ Agglutinin (WGA) staining

Cryosections were thawed at room temperature for 5 min and fixed in 4% PFA solution for 15 min. Following three washing steps with PBS for 5 min, slides were covered with Alexa Fluor 594 conjugated Wheat Germ Agglutinin (WGA) (w11262, Invitrogen) and DAPI for 30 min. Sections were washed with PBS for 1 min each for three times and sealed with coverslips using Epredia™ Shandon™ Immu-Mount™ (Thermo Fischer Scientific) for subsequent examination under the fluorescence microscope (DMi8; Leica Microsystems, Wetzlar, Germany).

### Picrosirius red (PSR) staining

Cryosections were thawed and fixed in 4% PFA solution for 30 min. They were washed with dH_2_O and stained with 0.01% PSR solution (Morphisto, Offenbach, Germany) for 1h. The slides were washed with dH_2_O twice and dehydration in an ascending ethanol series was performed for 2 min each (50%, 75%, 100%). Dehydration ended with incubation for 5 min each in ethanol/xylol 1:1, xylol and rotihistol twice (ROTI-Histol; Carl Roth, Karlsruhe, Germany). Sections were sealed with coverslips using Entellan™ (Merck, Darmstadt, Germany) for subsequent examination under the fluorescence microscope (DMi8; Leica Microsystems, Wetzlar, Germany).

### Echocardiography

Cardiac echocardiographic assessments were performed on a Vevo 1100 (VisualSonics, Amsterdam, The Netherlands) using a 30-MHz probe especially developed for mice. All measurements were conducted by an experienced veterinarian. In brief, mice were kept under slight isoflurane anesthesia, and short-axis images were acquired at the midpapillary and apical levels of the left ventricle (B- and M-mode), as previously described (Hofmann *et al*, 2012; Lindsey *et al*, 2018; Weirather *et al*, 2014).

### Experiments on isolated cardiomyocytes

Cardiac myocytes were isolated by enzymatic digestion and experiments performed as described previously by Nickel *et al*. (Nickel *et al*, 2020; Nickel *et al*, 2015) and Kohlhaas et *al.*(Kohlhaas *et al*, 2017). In brief, isolated adult ventricular myocytes were field-stimulated at 37°C with a stimulation rate of 0.5 Hz and superfused with Normal Tyrode`s (NT) solution containing (in mM): NaCl 130, KCl 5, MgCl_2_ 1, CaCl_2_ 1, Na-HEPES 10, Na-pyruvate 2, ascorbic acid 0.3 and glucose 10, pH 7.4. After 120 s, cardiac myocytes were superfused with NT solution containing 30nM isoprenaline. When the Isoprenaline-induced increase in contractility became evident, the frequency was set to 5 Hz. After 3 min, stimulation at 0.5 Hz was resumed and Iso was washed out. Finally, the auto fluorescence of NAD(P)H (excitation: λ=340nm; emission λ=450nm) and FAD (excitation: λ=488nm; emission λ=520nm) were recorded using a customized manually IonOptix set-up, was calibrated using FCCP (5µM) and NaCN (4µM). In another set of experiment based on the same protocol, cytosolic Ca^2+^ levels, mitochondrial membrane potential (Δψ_m_) and ROS production of intact cardiac myocytes were monitored. For this set of experiments, a customized automatic IonOptix set-up and an NT solution without Na-pyruvate and ascorbic acid was used. For Ca^2+^ and Δψ_m_ measurements the cells were loaded with the fluorescent Ca^2+^ indicator indo-1 acetoxymethyl ester (AM) (excitation: λ=340nm; emission λ=405 / 485nm) and tetramethyl-rhodamine methyl ester (TMRM (excitation: λ=540nm; emission λ=605nm), a membrane-permeant cation which accumulates across the inner mitochondrial membrane depending on Δψ_m_. ROS production was measured in CMs loaded with dichlorofluorescin (DCF) for 20 min at 37°C (λexc/λem 488/525nm); ROS specificity was tested with 1 mM H_2_O_2_ at the end of the protocol.

Sarcomere shortening were analysed by IonWizard Software (IonOptix, Dublin, Ireland). Redox status of NAD(P)H / FAD, ROS production and Δψ_m_ were analysed in a customized Excel sheet. Ca^2+^ transients were analyzed by using CYTOCYPHER Software. All graphs and statistic were performed in GraphPad Prism 7.

### Single cell multione ATAC and Gene expression analyses

After isolation of nuclei from heart LV using the 10x Genomics Chromium Nuclei Isolation kit (10x Genomics, Pleasonton, CA), the Chromium Next GEM Single Cell Multiome ATAC + Gene Expression (GEX) kit (10x Genomics, Pleasonton, CA) for simultaneous snRNA-seq and snATAC-seq analyses was employed following the manufacturer’s instructions. In brief, the nuclei suspensions were first incubated in a transposition mix. During this step, the included transposase enters the nuclei and fragments the DNA in open chromatin regions while adapter sequences are bound to the ends of the newly generated DNA fragments simultaneously. Single Cell Multiome ATAC + GEX Gel Beads in which the nuclei are embedded facilitate both the addition of a poly(dT) sequence for barcoded full-length cDNA generation from poly-adenylated mRNA, and the addition of a spacer sequence for barcode attachment to transposed DNA fragments. The Gel Bead Emulsions (GEMs) used for these analyses were generated on a Chromium Controller (10x Genomics, Pleasonton, CA) using the Next GEM Chip J Kit (10x Genomics, Pleasonton, CA). After incubation of GEMs for production of the 10x Barcoded DNA from transposed DNA (for ATAC) and the 10x Barcoded, full-length cDNA from poly-adenylated mRNA (for GEX) and a quenching step to halt the reaction, the GEMs were broken up and pooled fractions were recovered. The barcoded transposed DNA and full-length cDNA from the post GEM-RT reaction mixture were purified using silane magnetic beads. For library construction both barcoded products were then separately amplified via PCR (cycler info), with enzymatic fragmentation and size selection optimizing cDNA amplicon size. ATAC and GEX libraries were both sequenced on a NovaSeq 6000 platform (Illumina, San Diego, CA) using separate S2 flow cells due to different sequencing parameters. We targeted 30.000 reads per nucleus for the ATAC library and 50.000 reads per nucleus for the GEX library.

### Read alignment and quantification

Sequencing reads from the four 10x Genomics Multiome libraries were processed with Cell Ranger ARC v2.0.2 (cellranger-arc count, default parameters) against the 10x Genomics pre-built mouse reference refdata-cellranger-arc-GRCm39-2024-A (GRCm39/mm39 assembly). Cell Ranger ARC outputs were used as input for all downstream analyses.

### Pre-processing of single-cell multiome (RNA, ATAC) datasets

Data was analyzed using R v4.4.2, Seurat version v5.3.1 and Signac v1.16.0 using the standard pipeline. In brief, data was filtered retaining nuclei if nCount_RNA > 500, percent.mito < 20, 100 < nCount_ATAC < 100,000, nucleosome_signal < 2, and TSS.enrichment > 1. Before doublet removal, the 18,950 QC-filtered nuclei were jointly embedded to remove low-quality clusters. RNA and ATAC counts were processed by the standard pipeline and a weighted-nearest-neighbour graph was built from PCA dimensions 1–50 and LSI dimensions 2–50 (FindMultiModalNeighbors, 20 neighbours; LSI dimension 1 excluded, as it reflects sequencing depth) and clustered with SLM (algorithm = 3, resolution 0.3). Two clusters without coherent marker expression (299 nuclei) were removed. Doublets were identified with scDblFinder v1.23.4 (Bioconductor 3.20) on the RNA count matrix, run separately per sample, only singlets were kept for all downstream analyses. After doublet removal, the 17,048 singlet nuclei were re-processed on the RNA modality alone: SCTransform normalisation, PCA (50 components), shared-nearest-neighbour graph and UMAP on the first 30 components, and Louvain clustering at resolution 0.3. Clusters were annotated by marker-gene expression (Fig. S4C); one small cluster (28 nuclei) lacking canonical marker support was excluded, giving 17,020 nuclei in 11 cell types. To obtain a clean cardiomyocyte population, cardiomyocyte-annotated nuclei (2,860) were further filtered: a 156-nucleus cluster with low complexity (median 790 vs ≈2,500 detected genes), low counts (median 1,164 vs ≈6,700 UMIs) and elevated mitochondrial fraction (7.4% vs ≈1.2%) was excluded, and nFeature_RNA > 1,000 and percent.mito < 5 were applied to all remaining cardiomyocytes, yielding 2,514 nuclei (fl/fl1 = 804, fl/fl2 = 370, −/−1 = 800, −/−2 = 540).

### Principal component analysis of CM pseudobulks

Raw UMI counts of clean cardiomyocytes were summed per sample. The four pseudobulk profiles were loaded into DESeq2 v1.46.0 (design ∼ rep_group + genotype), genes with ≥ 5 counts in ≥ 2 samples were retained, and counts were variance-stabilised (vst, blind = FALSE). PCA (prcomp, centred, unscaled) was run on all retained genes. The fraction of variance in each PC score explained by rep_group and by genotype was obtained from univariate linear models (R²): PC1 was explained by rep_group (R² = 0.998; genotype R² = 0.000) and PC2 by genotype (R² = 0.942; rep_group R² = 0.000). At the single-nucleus level (SCTransform PCA of the clean cardiomyocytes) the same structure was observed (PC1 ∼ rep_group R² = 0.88; PC2 ∼ genotype R² = 0.55). The rep_group covariate pairs the samples along this dominant non-genotype axis, {fl/fl1, -/-2} (group A) versus {fl/fl2, -/-1} (group B); because each group contains one control and one knock-out animal, genotype is orthogonal to rep_group.

### Pseudobulk differential expression analysis

Differential expression between -/- and fl cardiomyocytes was tested with DESeq2 on per-sample pseudobulk counts (raw UMI sums over clean cardiomyocytes; genes with ≥ 10 counts in ≥ 2 samples retained, 12,801 genes) with the design ∼ rep_group + genotype (fl as reference level), Wald test and default independent filtering. Log2 fold changes were shrunk with apeglm v1.28.0 (lfcShrink, coefficient genotype_KO_vs_fl). P-values were Benjamini–Hochberg-corrected; genes with padj < 0.05 were called differentially expressed (114 genes: 33 up in KO, 81 down in KO; observed minimum |log2FoldChange| = 0.70).

Two robustness criteria were then applied to define a high-confidence set:

1. Per-pair concordance. Within each rep_group, per-gene log2 fold changes were computed on size-factor-normalised pseudobulk counts for pair A (-/-2 vs fl/fl1) and pair B (-/-1 vs fl/fl2). A DEG was called pair-concordant if both pair fold changes had the same sign as the model estimate; 113 of 114 DEGs were testable for pair concordance (Ighm was excluded as not testable in both pairs); all 113 were concordant. (Pearson r between pair A and pair B log2FC = 0.85 across the 114 DEGs; 0.89 across the high-confidence set).
2. Depth-matched downsampling. To exclude sequencing-depth effects, per-nucleus UMI counts were downsampled (scuttle::downsampleMatrix v1.16.0, prop = min (1, target / nCount_RNA)) so that both genotypes had the same median nCount_RNA (target = the lower of the two genotype medians). Downsampled counts were re-aggregated per sample and the DESeq2 model was re-fitted. Of the 114 DEGs, 113 remained testable and 67 remained significant (padj < 0.05) after depth-matching; shrunken log2FCs were highly concordant between the full and depth-matched models (Pearson r = 0.93 across the 114 DEGs; r = 0.999 across the 67).

Transcript-level changes of histone deacetylases were taken directly from the clean-cardiomyocyte pseudobulk DESeq2 model (∼ rep_group + genotype, n = 4 mice; apeglm-shrunken log2 fold change -/- vs fl/fl, lfcSE and Benjamini–Hochberg-adjusted P from the genome-wide test)

To summarise whether canonical downstream targets of the proposed HDAC4–MEF2/ERR/PPAR axis change in the predicted direction, eight genes were grouped into two functional modules with an *a priori* expected increase in KO cardiomyocytes: MEF2/ERR/PPAR metabolic targets (Slc2a4, Cpt1b) and MEF2-dependent genes of sarcomere structure and energy supply (Myh6, Myh7, Tnnt2, Tnnc1, Actc1, Ckm). For each gene the shrunken log2 fold change (-/- vs fl/fl), lfcSE and adjusted P were taken from the same pseudobulk DESeq2 model.

### Gene set enrichment analysis

Pre-ranked GSEA was performed with gseapy v1.1.11 on all 12,801 tested genes ranked by the signed −log10 P value of the pseudobulk DESeq2 test (sign = direction of log2FC, -/- vs fl; 1,000 permutations, gene-set size 15–500, seed 42). Gene sets were the Enrichr libraries GO_Biological_Process_2023 and KEGG_2019_Mouse (organism = mouse). Terms with Benjamini–Hochberg FDR q < 0.05 were considered significant; oxidative-metabolism terms up-regulated in -/- included mitochondrial ATP synthesis coupled electron transport (GO:0042775; NES 2.22, q = 0.0019), cellular respiration (GO:0045333; NES 2.04, q = 0.016), aerobic respiration (GO:0009060; NES 1.99, q = 0.027) and KEGG oxidative phosphorylation (NES 2.27, q < 0.001).

### ATAC accessibility analysis

For the clean cardiomyocyte nuclei, peaks were re-called per sample from the Cell Ranger ARC fragment files with MACS2 v2.2.9.1 through Signac CallPeaks (default settings: --nomodel --shift -100 --extsize 200 --call-summits, effective genome size 2.7 × 10⁹), yielding 24,833 (fl/fl1), 31,125 (fl/fl2), 50,445 (-/-1) and 33,507 (-/-2) peaks. Per-sample peaks were merged (GenomicRanges::reduce) and merged regions supported by peaks in ≥ 2 of the 4 samples were retained, giving a consensus cardiomyocyte peak set of 34,082 peaks (median width 583 bp). Fragment counts per peak and nucleus were re-quantified per sample (FeatureMatrix) and assembled into a ChromatinAssay. The ATAC embedding was computed by TF-IDF normalisation, SVD on all peaks (FindTopFeatures, q0) and UMAP/kNN on LSI dimensions 2–30 (dimension 1 excluded as depth-correlated), with SLM clustering at resolution 0.1.

The fraction of variance in each of the first 30 LSI dimensions explained by rep_group and by genotype was computed by univariate linear regression of the LSI scores of each nucleus on the respective covariate (mean R² over 30 dimensions: rep_group 0.018, genotype 0.009; LSI 1: rep_group 0.26, genotype 0.13).

Differential accessibility was tested on per-sample pseudobulk peak counts (fragment counts summed over clean cardiomyocyte nuclei; peaks with ≥ 10 counts in ≥ 2 samples, 20,483 peaks) with DESeq2 using the same design as for RNA (∼ rep_group + genotype; Wald test; unshrunken log2FC from results, alpha = 0.05). No peak reached padj < 0.05 (17 peaks nominal P < 0.05). Per-pair log2 fold changes (pair A = -/-2 vs fl/fl1, pair B = -/-1 vs fl/fl2; size-factor-normalised counts, pseudocount 1) were essentially uncorrelated across all tested peaks (Pearson r = 0.047).

### Cicero co-accessibility

Cicero v1.24.0 (monocle3 v1.4.26 / monocle v2.34.0) was run on the clean cardiomyocyte nuclei pooled across the four samples using the consensus peak counts. Peaks without counts were removed and nuclei with 500–15,000 total fragment counts in peaks were retained (2,040 nuclei, 34,010 peaks). Nuclei were embedded by LSI and UMAP (monocle3 defaults), aggregated into Cicero meta-cells (make_cicero_cds, default k = 50), and co-accessibility was estimated with run_cicero using mm39 chromosome sizes and default parameters (500-kb windows, 250-kb distance constraint), yielding 681,312 peak–peak connections. Peaks were linked to genes with CellOracle v0.20.0 (motif_analysis.get_tss_info, reference mm39, which assigns peaks overlapping an annotated TSS to that gene, followed by integrate_tss_peak_with_cicero, which extends each TSS peak’s gene assignment to all peaks co-accessible with it). This produced 102,152 peak–gene links (16,719 TSS-overlapping peaks with co-accessibility score 1.0 and 85,433 distal links; mean score 0.19). Distal peaks were considered cis-regulatory for a gene at co-accessibility ≥ 0.80 (CellOracle default, used for the base GRN) and, in a sensitivity sweep, at ≥ 0.25, ≥ 0.15 and ≥ 0.10.

### Motif enrichment in DEG cis-regulatory regions

Transcription-factor motifs were scanned in all linked peaks at each co-accessibility threshold with CellOracle’s TFinfo.scan (gimmemotifs v0.17.2, default vertebrate motif database gimme.vertebrate.v5.0, FPR 0.02, motif-score threshold 10, genome mm39 via genomepy v0.16.3). A gene was scored as carrying a motif if any of its linked peaks contained a hit for that motif. Of the 1,092 motif labels in the database, 426 whose transcription factor was detected in the cardiomyocyte pseudobulk RNA data (baseMean > 0 in the DESeq2 table) were tested.

Enrichment was tested per motif by one-sided Fisher’s exact test (alternative = “greater”) on a 2 × 2 table of (foreground vs background) × (motif present vs absent):

- Foreground: DEGs (padj < 0.05) in the tested direction, excluding mitochondrial/ribosomal genes and a list of 30 non-cardiomyocyte lineage markers, and with at least one linked peak at the threshold (up in -/-: 30 genes, 24 covered; down in -/-: 81 genes, 53 covered).
- Background: all genes tested by DESeq2 with baseMean > 1 that were not DEGs, after the same exclusions, with at least one linked peak (8,538 genes, 7,872 covered).

Motifs with identical contingency tables (redundant motif variants for the same factor or family) were collapsed into one test before multiple-testing correction, leaving 375– 391 tests per direction and threshold; P-values were Benjamini–Hochberg-corrected within each direction × threshold combination. Enrichment was tested separately for -/- up and -/- down DEGs at co-accessibility thresholds 0.80, 0.25, 0.15 and 0.10. With this foreground the Mef2b motif was enriched among -/- up DEGs at co-accessibility ≥ 0.10 (7/24 foreground vs 363/7,872 background genes; OR = 8.8, P = 6.5 × 10⁻⁵, padj = 0.025), with Mef2d at trend level (padj = 0.058). Restricting the foreground to the 67 high-confidence DEGs (18 -/- up, 14 covered) gave the same ranking at reduced power (Mef2b padj = 0.096). Given the high sequence similarity of MEF2 paralog PWMs (*Mef2a*, *Mef2b*, *Mef2c*, *Mef2d*), enrichment results are interpreted at the MEF2-family level rather than as paralog-specific assignments.

### Direction specificity of MEF2-family motif enrichment

To test whether MEF2 motif enrichment is specific to genes up-regulated in -/- cardiomyocytes, the motif-enrichment test was run identically on the two directions of the high-confidence DEG set at co-accessibility ≥ 0.10: genes up in -/- (18 high-confidence DEGs, 14 with linked peaks) and genes down in -/- (49 high-confidence DEGs, 35 with linked peaks), each against the same background. Each of the 1,091 motifs of the gimmemotifs vertebrate database with at least one hit was tested by one-sided Fisher’s exact test and P values were Benjamini–Hochberg-adjusted across all motifs within each direction (no transcription-factor universe filter or redundant-motif collapsing was applied in this panel). Bars show −log10 of the adjusted P value for the four MEF2 paralog motifs; the dashed line marks padj = 0.05. Among KO-up genes the MEF2 motifs ranked at the top of the motif list but did not reach padj < 0.05 after correction for 1,091 tests (Mef2b: 5/14 foreground genes, OR = 11.9, P = 2.6 × 10⁻⁴, padj = 0.096; Mef2d: OR = 7.8, P = 1.6 × 10⁻³, padj = 0.18; Mef2a and Mef2c: OR ≈ 3, padj = 0.76), whereas among KO-down genes no MEF2 motif showed any enrichment (OR 1.3–2.0, all padj = 1.0), indicating that the MEF2 signal is confined to the up-regulated direction.

### Software versions

Cell Ranger ARC 2.0.2; R 4.4.2 with Bioconductor 3.20; Seurat 5.3.1 (SeuratObject 5.2.0); Signac 1.16.0; DESeq2 1.46.0; apeglm 1.28.0; scDblFinder 1.23.4; scuttle 1.16.0; chromVAR 1.30.1; motifmatchr 1.30.0; TFBSTools 1.44.0; JASPAR2022 0.99.8; BSgenome.Mmusculus.UCSC.mm39 1.4.3; EnsDb.Mmusculus.v79 2.99.0 (gene annotation of the ChromatinAssay); Cicero 1.24.0; monocle3 1.4.26; monocle 2.34.0; ComplexHeatmap 2.22.0; ggplot2 4.0.1; MACS2 2.2.9.1; samtools 1.23; bedtools 2.31.1; Python 3.10.19; CellOracle 0.20.0; gimmemotifs 0.17.2; genomepy 0.16.3; gseapy 1.1.11; scanpy 1.11.5; pandas 1.5.3; numpy 1.26.4; scipy 1.15.2; statsmodels 0.14.5; pybedtools 0.12.0.

### Code and data availability

Analysis notebooks and scripts (peak calling, Cicero/CellOracle pipeline, differential expression, GSEA, motif enrichment and figure generation) are available at GitHub [https://github.com/Mesi395/eichenlaub_ratkai_2026-kdm6a]. Raw sequencing data and Cell Ranger ARC outputs have been deposited at [GSE357913].

### Author contributions

Conceptualization: M.B., U.H.; Formal analysis: L.E., E.R., M.B.; Funding acquisition: M.B., U.H. J.P.J.; Investigation: L.E., E.R., N.G., M.B.; Methodology: A.N., M.K., U.H. N.G., C.M., F.I., E.R.; Resources: U.H., C.M., M.B., J.P.J.; Supervision: M.B., U.H., J.P.J., A.N. M.K.; Validation: M.K., N.G., F.I.; Visualization: L.E., E.R., M.B.; Writing-original draft: M.B.; Writing-review & editing: M.B., U.H., J.P.J., E.R., A.N., M.K.

## Acknowledgements

The authors thank Helga Wagner, Anja Sauer, Andrea Leupold, Lisa Popiolkowski, Annette Berbner and Joshua Zeitvogel for excellent technical assistance.

